# Introducing Multi-Task Adaptations for Tabular Foundation Models to Predict HIV Resistance to Broadly Neutralizing Antibodies

**DOI:** 10.64898/2026.12.09.772267

**Authors:** Julia Hellmig, Jonas Bieber, Dominic Behling, Jules Kreuer, Sven Bizu, Nico Pfeifer

## Abstract

**Motivation:** Broadly neutralizing antibodies (bNAbs) are promising agents for the treatment and prevention of HIV infection. Therefore, predicting whether a given bNAb neutralizes a particular viral strain is valuable for personalized treatment recommendations. Neutralization measurements are expensive and time consuming, and there are insufficient samples to train machine learning models with high accuracy for individual antibodies. Sharing information across related antibodies through multi-task learning could improve model performance.

**Results:** We present a multi-task extension of the tabular foundation model TabPFN-2.5 that injects bNAb similarity as a bias into the model’s sample attention. Restricting shared training data to antibodies of the same epitope-binding class and adding a statistics-derived Jaccard-similarity bias both improve performance. Our model outperforms the GNL method on 29 of the 30 and the ENS (LBUM) method on 22 of 33 bnABs. We further show that the model predicts neutralization for bNAbs unseen during training with only small losses in performance.

**Availability and Implementation:** https://github.com/JuHe0311/MT-TabPFN_HIV-bNAb-neutralization.git

**Supplementary information:** Supplementary data are available at Bioinformatics online.

## 1. Introduction

According to the World Health Organization, an estimated 40.8 million individuals were living with the human immunodeficiency virus (HIV) in 2024 (World Health Organization, 2024). The treatment of choice for HIV infection at present is antiretroviral therapy (ART). ART is typically comprised of lifelong combination therapy involving multiple antiretroviral medications, which has been demonstrated to reduce the risk of treatment failure and the emergence of drug resistance, but is associated with adverse effects and substantial treatment burden (Gandhi et al., 2025). In recent years, broadly neutralizing antibodies (bNAbs) have emerged as a promising complementary strategy for both the treatment and prevention of HIV infection (Corey et al., 2021). bNAbs are designed to target highly conserved structural elements of the viral envelope glycoprotein (Env). By binding to the virus, they inhibit viral entry into the host cell and engage immune effector functions. The Env sequence demonstrates notable genetic diversity, exhibiting sequence variation of up to 30% among HIV-1 subtypes (Moore, 2018). This sequence diversity complicates the selection of bNAbs that are effective against individual viral strains, thus motivating the use of computational approaches for predicting bNAb neutralization. According to their epitope specificity, bNAbs are commonly classified into five distinct groups: the membrane-proximal external region (MPER), the CD4 binding site (CD4bs), the third constant region and the third variable loop (C3/V3), the first and second variable loops (V1/V2), and an “other” category for all other bNAbs (Sok and Burton, 2018). Several computational approaches have been developed to predict bNAb neutralization. Early computational studies employed classical machine learning (ML) methods, including gradient-boosted trees, support vector machines (SVMs) with sequence kernels, elastic net regression, and random forests (RFs) (Hake and Pfeifer, 2017; Rawi et al., 2019; Williamson et al., 2021). More recent approaches have incorporated deep learning models (Buiu et al., 2016; Conti and Karplus, 2019) and pretrained protein language models (Igiraneza et al., 2024). Multi-task (MT) learning jointly trains models on multiple related tasks, enabling information sharing across tasks and potentially improving generalization. The utilization of MT learning is particularly advantageous in scenarios where the available training data for individual tasks is limited. In such cases, related tasks can offer supplementary information. A number of studies have employed MT learning to bNAb neutralization prediction by treating individual bNAbs as related prediction tasks (Dănăilă and Buiu, 2022; Igiraneza et al., 2024; Shimagaki et al., 2026).

The CATNAP tool provides a database of bNAb neutralization measurements, covering 1,155 distinct antibodies (as of July 2026) (Yoon et al., 2015). This neutralization data is highly unevenly distributed across antibodies, with many of them having only a limited amount of data available. This data scarcity limits the feasibility of training accurate models separately for each bNAb. MT learning can alleviate this limitation by allowing bNAbs with fewer measurements to benefit from data available for related bNAbs. The relatedness between bNAb-specific tasks arises from three sources. First, all tasks share the same prediction objective, label definition, and input feature space. Second, bNAbs within the same epitope-binding class recognize overlapping or structurally related regions of Env. Third, bNAbs have been tested against partially overlapping panels of viruses.

TabPFN is a tabular foundation model pretrained on millions of synthetically generated tabular datasets. It often outperforms other state-of-the-art (SOTA) machine learning models for tabular data, like random forests and gradient boosted trees (Hollmann et al., 2025; Grinsztajn et al., 2025). Sequence data can be represented as tabular data by encoding multiple sequence alignments, with each alignment position represented as a separate column. Existing MT extensions of TabPFN stack several target variables per sample and predict them jointly (Cureton and Armanfard, 2026), or fine-tune the model on domain data with task-specific output heads (Sinodinos et al., 2026). Such designs are scoped to a small number of targets, at most five target columns, with ten classes each, in the case of Cureton and Armanfard (2026), and five properties in Sinodinos et al. (2026), whereas the panel considered here comprises 33 bNAbs, and the reported MT advantage of Cureton and Armanfard (2026) diminishes as the number of targets grows and the correlation between them falls. Both routes also require training: either continued pretraining on a purpose-built synthetic prior (Kolberg et al., 2025), which requires domain knowledge and doesn’t guarantee transfer to other settings, or gradient-based fine-tuning on the target domain. We therefore leave the pretrained TabPFN-2.5 model unchanged and instead present a MT extension that predicts bNAb neutralization by injecting bNAb similarity information as a bias into the model’s sample attention. We trained and evaluated our approach using bNAb–virus neutralization assay data from CATNAP, where it outperforms two current state-of-the-art (SOTA) methods for HIV bNAb neutralization prediction on a majority of the tested bNAbs.

## 2. Data and Methods

### 2.1 Data Preprocessing

We retrieved HIV sequences as multiple sequence alignments, bNAb epitope-binding class information, and virus-antibody neutralization assay data from CATNAP (Yoon et al., 2015). To maximize comparability with the results of the current SOTA models for bNAb neutralization prediction, we adopted the samples, neutralization label, and exact train and test splits from Igiraneza et al. (2024). For the comparison with the Grouped Neutralization Learning (GNL) model from Shimagaki et al. (2026), we used the same snapshot from 2021 which was used in their work.

#### 2.1.1. Antibody data preparation

We used the same 33 bNAbs (13,973 samples across 1,068 different viruses) and epitope-binding class assignments as in the study by Igiraneza et al. Additionally, we assigned 337 of their accessory antibodies, which were used in their fine-tuning stage, to one of the five epitope-binding classes (CD4bs, MPER, C3/V3, V1/V2, or ‘other’) based on CATNAP annotations. We removed 41 accessory antibodies for which class-assignment was impossible, reducing the original 27,949 accessory antibody samples to 24,857. We used two different MT settings for our models:

- MT-all: All antibodies, independent of their epitope-binding class were used during model training. One MT-TabPFN model for all bNAbs is trained. This corresponds to the approach of Igiraneza et al.
- MT-class: Only antibodies from the same epitope-binding class were used during model training. One MT-TabPFN model per epitope-binding class is trained.

#### 2.1.2. Virus Sequence Encoding

Aligned HIV Env sequences were retrieved from the CATNAP database in March 2026. These sequences are available for download in the archive section of the CATNAP web server (Yoon et al., 2015).

The sequences were kept in the amino acid alphabet and expanded to 1,133 positional features. Unless specified otherwise, all virus sequence positions were used for the final models; in the only-epitopes setting, only specific features were used as can be seen in Figure 1 in the supplementary material.

**Figure 1.**
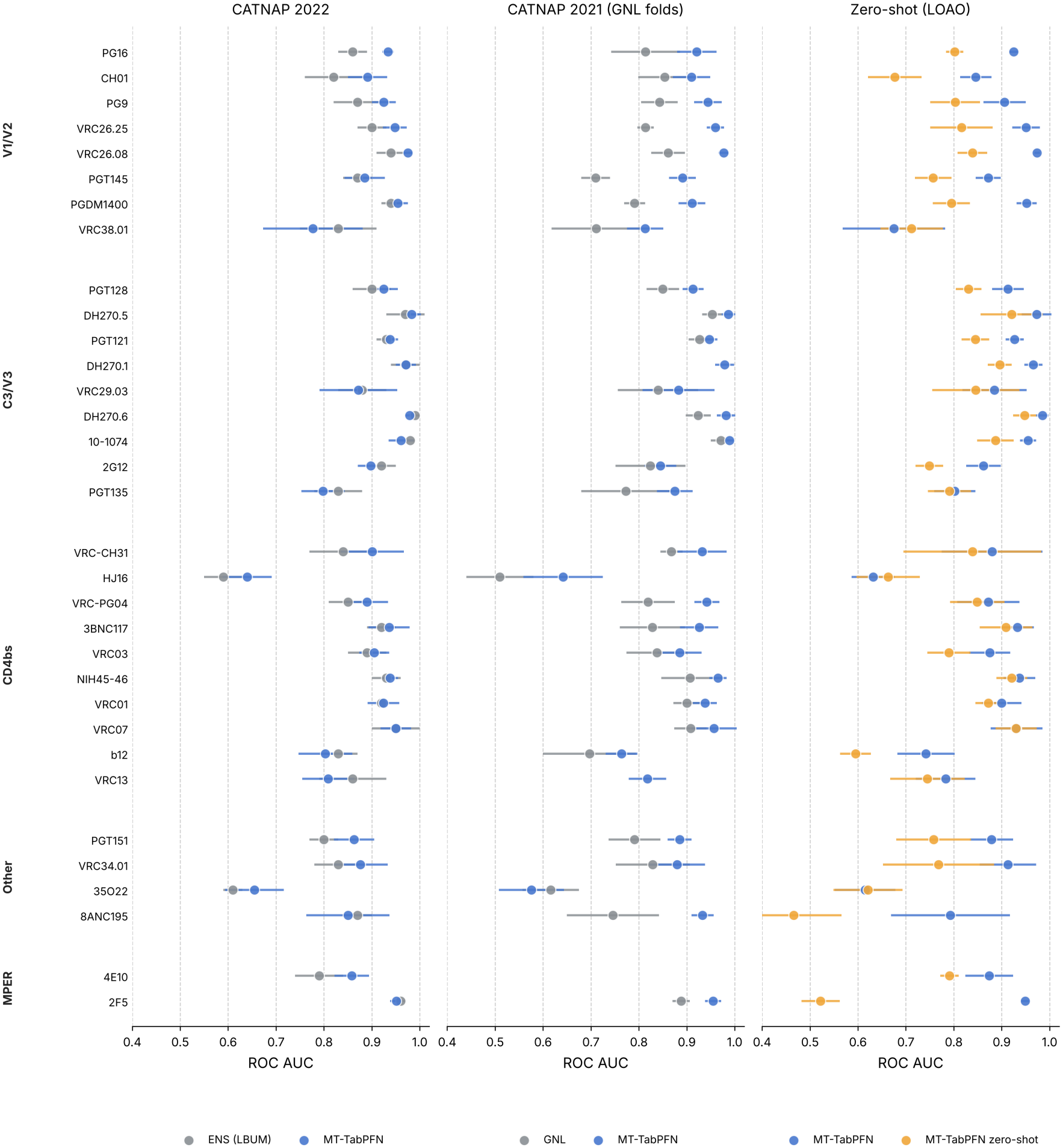
Comparison of MT-TabPFN to state-of-the-art models and its zero-shot generalization, across all 33 bNAbs. Each row is one bNAb, grouped by epitope-binding class. Dots mark mean AUROC and horizontal bars the standard deviation across the five folds. **(a)** MT-TabPFN (blue; MT-class setting with accessory antibodies and the Jaccard bias) versus the ENS (LBUM) model (Igiraneza et al., 2024) (grey) on the CATNAP 2022 data. **(b)** The same MT-TabPFN model (blue) versus the GNL model (Shimagaki et al., 2026) (grey) on the CATNAP 2021 data; for three antibodies (VRC13, 4E10 and DH270.1) no GNL results were available. **(c)** Zero-shot leave-one-antibody-out MT-TabPFN (yellow) versus the standard MT-TabPFN (blue), both in the MT-class setting with accessory antibodies and no bias term.

### 2.2. Models

#### 2.2.1. TabPFN Single Task (ST-TabPFN)

TabPFN-2.5 is a transformer-based model that is pre-trained on a wide range of synthetic tabular datasets, enabling it to perform Bayesian-style inference and accurate prediction on unseen tabular classification tasks without task-specific training (Grinsztajn et al., 2025). Within the transformer blocks, the model performs feature- and sample-wise attention. In the single task (ST) setting, we fitted TabPFN models for each of the 33 bNAbs individually, i.e., training and test data consisted exclusively of the data from the respective antibody.

#### 2.2.2. MT-TabPFN

To utilize TabPFN for MT learning problems, we developed two ways of injecting task information into the model. The first method involves adding a column that represents the task to which a sample belongs. This task-column is added by default to all MT-TabPFN models. The second, more sophisticated method utilizes the cross-attention between samples performed in each layer. Cross-attention is biased according to a bias matrix, where each value Σ_*i,j*_ between two samples *i* and *j* quantifies the similarity between their respective antibodies. The bias is added to the raw attention scores before the softmax in each attention layer of the model as depicted in (1). We add *log*(Σ), rather than Σ itself, since empirically, this improved performance. Working with log(Σ), allows us to interpret the entries in *B* as directly reweighting the linear combination of values *V*_*i*_.

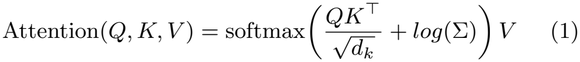

The following subsections describe the different bias matrices used for the MT-TabPFN model in the experiments.

#### 2.2.3. MT-TabPFN No bias

This model is equivalent to vanilla TabPFN. The task-column is added, but no bias matrix is added to the sample cross-attention scores. This setting can be interpreted as a baseline for the MT models, to demonstrate how TabPFN handles MT settings without additional changes.

#### 2.2.4. MT-TabPFN Uniform bias

As the simplest definition of a bias, we assign a fixed similarity value to all antibodies within an epitope-binding class *E* = *{*CD4bs, MPER, C3*/*V3, V1*/*V2, other*}*. For two antibodies *A* and *B*, with *E*_*A*_ ∈ *E* and *E*_*B*_ ∈ *E*, we define epitope-binding class similarity as follows:

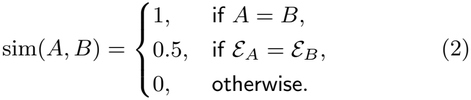

The entry in the bias matrix Σ in Equation (1) for two samples is set to the similarity sim(*A, B*) of their respective antibodies *A, B*.

#### 2.2.5. MT-TabPFN fold-wise Jaccard bias

The Jaccard bias is a data-driven method of determining antibody similarity: Two bNAbs are considered similar if they neutralize a similar set of viruses in the training set. For a pair of bnAbs *A* and *B*, let *V*_*AB*_ be the set of viruses that both of them were tested against (their shared panel). On this shared panel, let *N*_*A*_ and *N*_*B*_ be the subsets of viruses neutralized by *A* and *B*, respectively. Ignoring special edge-cases (see the supplementary material), the Jaccard similarity *J* (*A, B*) is then:

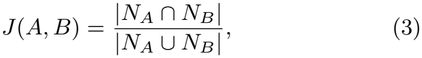

*J* (*A, B*) ranges from 0 (*A* and *B* neutralize no common viruses), to 1 (they neutralize the same viruses). Σ is then created in the same way as for the Uniform bias.

#### 2.2.6. Current SOTA models

In this work, we compare our approach to two other MT models developed for HIV neutralization prediction with bNAbs, namely, the ensemble model of the Igiraneza et al. (ENS (LBUM)) and the grouped neutralization learning method (GNL) developed by Shimagaki et al.. The ENS (LBUM) model incorporates an MT model called LBUM, which combines a pretrained bidirectional long-short-term-memory (LSTM) language model with learned per-antibody context vectors incorporated through an attention mechanism. The ensemble model averages the predicted probabilities from LBUM, a random forest, and a gradient boosted machine. GNL clusters antibodies based on the similarity of their neutralization profiles, performs cluster-wise linear regression on the principal components of the Env alignments with a penalty that couples the coefficients of similar antibodies, and then refines the results with a truncated singular value decomposition. Reported values for ENS (LBUM) are taken directly from their published results. Since raw prediction values for GNL were not published, we had to rerun the model to calculate the area under the reciever operator curve (AUROC) values for comparison with our model.

#### 2.2.7. Cross-validation and performance assessment scheme

Performance was assessed via 5-fold cross-validation, and predictive performance was quantified using AUROC values and average precision (AP). Reported results correspond to the mean and standard deviation across the five folds for each antibody. To compare our approach with the two SOTA models (LBUM and GNL), we reused their train and test splits to maximalize comparability.

## 3. Results

### 3.1. Using accessory antibodies

The TabPFN single-task (ST-TabPFN) model has proven to already be a strong baseline model for predicting HIV sensitivity to different bNAbs. Overall, it only performed marginally worse (AUROC −0.053) than ENS (LBUM). This is impressive, given that ST-TabPFN is fitted solely on data from one bNAb, meaning the sample size is significantly smaller than that of ENS (LBUM). This raises the question of whether the additional use of samples from other bNAbs and accessory antibodies can further improve the prediction performance of TabPFN. Table 1 shows the mean AUROC performance over epitope-binding classes for three models, ST-TabPFN, MT-TabPFN in the MT-all setting without adding any accessory antibodies and MT-TabPFN in the MT-all setting with accessory antibodies. MT-TabPFN without accessory antibodies shows small performance improvements in the CD4bs, MPER, and V1/V2 epitope-binding classes. The C3/V3 and other class do not benefit from the MT setting. With the addition of accessory antibodies, performance decreases for all binding classes. This demonstrates that adding more data is a trade-off between adding information and noise, particularly in a scenario where the model receives no external assistance in determining the mutual relevance of different antibodies.

**Table 1.** Pooled mean AUROC values over bNAbs from the same epitope-binding class, measuring the effect of adding accessory antibodies (abbreviated with acc.) in the MT-all setting. Win counts show the number of times a model has the best performance across all models. In the case of ties a win is added for both models.

|  |  | Mean AUROC |  |  | Win count |  |  |
| Epitope-binding class | *n* | Single-task | MT-all | MT-all + acc. | Single-task | MT-all | MT-all + acc. |
|---|---|---|---|---|---|---|---|
| CD4bs | 10 | 0.785 | **0.801** | 0.745 | 4 | 6 | 0 |
| C3/V3 | 9 | **0.900** | 0.878 | 0.832 | 8 | 1 | 0 |
| MPER | 2 | 0.818 | **0.831** | 0.806 | 1 | 0 | 1 |
| V1/V2 | 8 | 0.802 | **0.803** | 0.794 | 4 | 3 | 2 |
| Other | 4 | **0.772** | 0.672 | 0.617 | 3 | 0 | 1 |
| **Overall** | 33 | **0.821** | 0.809 | 0.769 | **20** | 10 | 4 |

### 3.2. Adding epitope-class data

Building on the prior findings, we asked ourselves whether restricting additional data to samples from antibodies belonging to the same epitope-binding class as the bNAb of interest would recover the performance loss that we observed above. Therefore, we trained individual models for the five different epitope-binding classes, adding only data from bNAbs and accessory antibodies belonging to the respective epitope-binding class. As shown in Table 2, MT-TabPFN, in the MT-class setting with accessory antibodies, outperforms ST-TabPFN and MT-TabPFN, in the MT-all setting, for all five epitope-binding classes. The largest improvements, compared to ST-TabPFN, can be observed in the V1/V2 (AUROC +0.086) and MPER (AUROC +0.093) classes. These results demonstrate that restricting additional data based on biological relatedness yields the expected benefit of MT-learning.

**Table 2.**
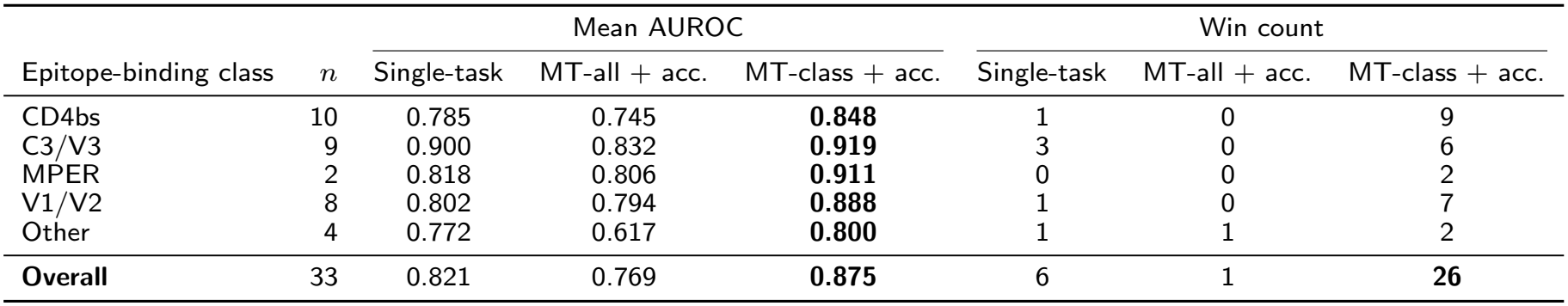
Mean AUROC and win counts pooled over bNAbs from the same epitope-binding classes. We compare the ST, MT-all and MT-class settings. The best mean per row is marked in bold; ties in the win count are assigned to both models.

### 3.3. Adding a bias term

We assessed whether adding a bias term to the cross-attention, which biases how much attention samples should pay to each other, could additionally improve the MT model’s performance. To verify that the added bias matrix reshapes attention as intended, we analyzed the attention mass distributions across all 24 attention blocks of the MT-TabPFN model. The results can be found in Figure 2 of the supplementary results.

We compared the MT-TabPFN model in the MT-class setting with accessory antibodies and no bias term to the same underlying model with two different bias terms (see (2) and (3)). The aggregated results over epitope-binding classes, can be found in Table 3. The individual results for all bNAbs can be found in the Supplementary materials. For all epitope-binding classes, except the MPER class the Jaccard bias term shows slight performance improvements compared to the same model without bias term. When looking at the win count rates, MT-TabPFN with the Jaccard bias has the best predictive performance for most CD4bs and V1/V2 bNAbs (7 and 4). The uniform bias leads to better performance in C3/V3 bNAbs. These results demonstrate that there is no single optimal MT model setting for every bNAb. Overall the Jaccard bias works well for most bNAbs, but if one wants to specialize the model specifically for one particular bNAb, the setting would need to be reevaluated.

**Table 3.** Mean AUROC and win counts pooled over bNAbs from the same epitope-binding classes. We compare the ST setting with the MT-class setting (MT-cl.) with no bias, uniform bias (unif.) or Jaccard bias (Jacc.) added to the attention scores. The best mean per row is marked in bold; ties in the win count are assigned to both models.

|  |  | Mean AUROC |  |  |  | Win count |  |  |  |
| Epitope-binding class | *n* | Single-task | MT-cl. no bias | MT-cl. unif. | MT-cl. Jacc. | Single-task | MT-cl. no bias | MT-cl. unif. | MT-cl. Jacc. |
|---|---|---|---|---|---|---|---|---|---|
| CD4bs | 10 | 0.785 | 0.848 | 0.864 | **0.870** | 1 | 0 | 5 | 7 |
| C3/V3 | 9 | 0.900 | 0.919 | **0.928** | 0.925 | 1 | 1 | 5 | 3 |
| MPER | 2 | 0.818 | **0.911** | 0.908 | 0.904 | 0 | 1 | 1 | 0 |
| V1/V2 | 8 | 0.802 | 0.888 | 0.899 | **0.911** | 1 | 0 | 3 | 4 |
| Other | 4 | 0.772 | 0.800 | 0.793 | **0.811** | 1 | 2 | 0 | 1 |
| **Overall** | 33 | 0.821 | 0.875 | 0.884 | **0.890** | 4 | 4 | 14 | **15** |

### 3.4. Comparison to State of the Art

To determine whether our model can compete with SOTA models, we compared the MT-TabPFN model, in the MT-class setting with accessory antibodies and the Jaccard bias, to two state of the art methods in bNAb HIV neutralization prediction: The GNL method from Shimagaki et al. (2026) and the ensemble model ENS (LBUM) of Igiraneza et al. (2024). The results show that compared to (ENS (LBUM)), MT-TabPFN shows superior performance in 22 out of 33 bNAbs, and equal performance for one bNAb (Figure 1(a)). On the CATNAP-2021 data with the cross validation folds of Shimagaki et al. (2026) (Fig. 1b), MT-TabPFN attained a higher ROC-AUC than GNL for 29 of the 30 bnAbs compared (mean ROC-AUC 0.898 vs 0.820; two-sided exact Wilcoxon signed-rank test, *W* = 6, *p* = 2.6 *×* 10^−8^). The gain was consistent across all five epitope-binding classes, with median improvements ranging from 0.039 (C3/V3) to 0.112 (V1/V2), and every bnAb in the V1/V2, C3/V3 and CD4bs classes favouring MT-TabPFN. The single exception was 35O22 (AUROC 0.576 vs 0.616), against which both methods perform close to chance.

### 3.5. Reducing the Feature Space

We wanted to assess whether the full Env peptide sequence was a necessary input for the model to perform well. Reducing the size of the input features significantly impacts the models’ runtime and memory usage. As transformer models, TabPFN’s computations scale quadratically with sequence length. With this in mind, we reduced the input features of the bNAbs to specific regions that are relevant for their respective epitope-binding class. The amino acid positions used for each epitope-binding class can be seen in Figure 1 in the Supplement Material. The results in Table 4 show that the mean AUROC difference between models trained and tested on the full Env sequence and models trained and tested on only the epitope-binding class relevant amino acid positions of Env is small to negligible across all epitope-binding classes.

**Table 4.** Effect of restricting input features to epitope-class-relevant amino acids from Env. Values are the mean paired difference in AUROC (restricted-features minus all-features) across the antibodies of each epitope-class. Positive values indicate that the restricted feature set performed better.

| Binding class | Mean difference in AUROC |
|---|---|
| CD4bs | +0.001 |
| C3/V3 | +0.009 |
| MPER | −0.020 |
| V1/V2 | +0.003 |
| Other | −0.002 |
| All antibodies | +0.002 |

While feature restriction does not improve the mean AUROC, it substantially reduces the model’s computational cost. Since the model trained on epitope-binding class-specific features performs similarly to the model trained on the full Env sequence for most epitope-binding classes while reducing costs, the former is an attractive default option when chosen appropriately.

### 3.6. Zero-Shot Prediction

To evaluate the model’s ability to generalize to unseen bNAbs we employed the leave-one-antibody-out (LOAO) setting. For this we removed all samples of a fixed bNAb from the training set and only used the samples for testing. We fitted the MT-TabPFN model in the MT-class setting with epitope-binding class specific accessory antibodies. Since calculating the Jaccard bias depends on the labels of the test samples we did not add a bias term in this setting.

Figure 1(c) suggests that zero-shot prediction does not appear to substantially decrease performance, particularly for the CD4bs and C3/V3 binding classes (median AUROC 0.877 → 0.844 for CD4bs and 0.927 → 0.846 for C3/V3). The “other” group shows an ambivalent picture. Zero-shot prediction for bNAb 35O22 works very well, in contrast to 8ANC195 which shows random performance under the zero-shot model. The bNAbs in the V1/V2 epitope-binding class show moderate performance loss in the zero-shot model but overall still strong prediction performance (median AUROC 0.915 → 0.798). This shows that our model is able to predict neutralization for most unseen bNAbs. The results for the two bNABs from the MPER class are particularly interesting, as these two behave very differently in the LOAO setting: 2F5 suffers a substantial loss in predictive performance, while 4E10 shows no significant drop. Although the Jaccard bias was not used in this experiment, Jaccard similarity is still a useful measure of how similar two bNAbs are, so looking at it offers a plausible explanation for this difference. Averaged over all five folds and all 32 accessory bNAbs, 4E10 achieves a mean Jaccard similarity of 0.658, compared to only 0.369 for 2F5. Therefore, 4E10 is markedly more similar to the other MPER accessory antibodies than 2F5, providing the model a with a stronger basis for generalization to it and making its zero-shot prediction easier.

## 4. Conclusion

In this work, we present a novel approach to predicting HIV-bNAb sensitivity based on a MT learning extension for the tabular foundation model TabPFN. Our approach outperforms the SOTA models developed by Igiraneza et al. (2024) and Shimagaki et al. (2026) for 22 and all, but one, of the 33/30 bNAbs tested, respectively. The ST TabPFN model’s strong performance demonstrates that TabPFN can perform well on this prediction task, even with a limited number of training samples and without domain-specific pre-training. Adding samples from other bNAbs to the training data improves performance for most bNAbs. Performance improves further when domain knowledge is used to restrict information sharing to bNAbs within the same epitope-binding class. Incorporating a data-derived bNAb similarity matrix into the sample-attention mechanism provides an additional improvement, demonstrating the benefit of explicitly modeling task-relatedness.

In addition to improved predictive performance, our approach inherits the computational efficiency of the TabPFN model. It does not require any domain-specific fine-tuning, and restricting the feature space to biologically relevant amino acids can increase efficiency further. However, this feature selection requires careful consideration, as binding-site annotations may be incomplete or imprecise, and masking additional Env regions can reduce predictive performance. Our results suggest that feature-space reduction entails a trade-off between computational efficiency and retaining sequence information relevant to neutralization.

To our knowledge, this is the first study to evaluate bNAb neutralization prediction in a leave-one-antibody-out (LOAO) setting, in which no measurement of the target bNAb is seen during training. The slight performance decrements observed in this setting demonstrate that our model generalizes to previously unseen bNAbs and can still reliably predict their neutralization capacity. This zero-shot capability stems directly from sharing information across antibodies rather than fitting each bNAb individually, and it is especially powerful for assessing resistance to newly isolated antibodies for which no assay data exists yet. An important observation is that no single MT configuration was optimal for all bNAbs. This is not unexpected, as bNAbs differ in their biological and statistical relatedness to other antibodies and consequently in the extent to which they can benefit from information sharing. We trained one model with a common parameter set for all bNAbs to provide a consistent evaluation, which may limit performance for bNAbs whose optimal MT setting differs. In practice, the configuration could be optimized for each bNAb, which is particularly relevant in bNAb recommendation, where neutralization by a specific candidate antibody is more important than a single globally optimal configuration.

Since the MT setting shares samples between antibodies, a viral strain may appear in the training set for an accessory antibody and in the testing set for the target bNAb. We retained this setup for comparability with the baselines, which are evaluated in the same manner. The strong performance of the ST-TabPFN model, in which this overlap cannot occur, indicates that our results are not dependent on it. Nonetheless, a benchmarking scheme with strain-disjoint splits across tasks would more cleanly separate virus-level from antibody-level generalization more cleanly and is left to future work.

Overall, our results demonstrate the effectiveness of combining a pre-trained tabular foundation model with multi-task learning guided by biologically and statistically informed task similarity in addressing the limited and unevenly distributed neutralization data available for bNAbs. The resulting framework is computationally efficient and can predict bNAb activity against viral strains even for antibodies unseen during training. Since this method is not limited to predicting bNAb neutralization, we expect it to transfer to similar MT problems in biology and medicine whenever a shared feature space of individually data-scarce, related tasks is encountered.

## 7. Data availability

The neutralization, sequence-alignments, and epitope-binding class data analysed in this work are publicly available at https://www.hiv.lanl.gov/components/sequence/HIV/neutralization/. The exact train/test splits and preprocessing were adopted from Igiraneza et al. (Igiraneza et al., 2024).

## 8. Author contributions statement

J.H., J.B., J.K., S.B., and N.P. conceived the experiment(s), J.H., J.B., and D.B. conducted the experiment(s), J.H., J.K., J.B. and N.P. analyzed the results. All wrote and reviewed the manuscript.

## 9. Acknowledgments

J.H. was a recipient of a grant from the Joachim Herz Stiftung. J.B. was a recipient of a grant from Wübben Wissenschaftsstiftung gGmbH. The authors used Claude Opus 5 for coding and writing assistance. All outputs were reviewed and verified by the authors, who take full responsibility for the content.

## References

C. Buiu, M. V. Putz, and S. Avram. Learning the relationship between the primary structure of hiv envelope glycoproteins and neutralization activity of particular antibodies by using artificial neural networks. International Journal of Molecular Sciences, 17(10):1710, 2016.

S. Conti and M. Karplus. Estimation of the breadth of cd4bs targeting hiv antibodies by molecular modeling and machine learning. PLoS comp. bio, 15(4):e1006954, 2019.

L. Corey, P. B. Gilbert, M. Juraska, D. C. Montefiori, L. Morris, S. T. Karuna, S. Edupuganti, N. M. Mgodi, A. C. Decamp, E. Rudnicki, et al. Two randomized trials of neutralizing antibodies to prevent hiv-1 acquisition. New England Journal of Medicine, 384(11):1003–1014, 2021.

C. Cureton and N. Armanfard. Tabpfn-mt: A natively multitask in-context learner for tabular data. arXiv preprint 2605.20234, 2026.

V.-R. Dănăilă and C. Buiu. Prediction of hiv sensitivity to monoclonal antibodies using aminoacid sequences and deep learning. Bioinformatics, 38(18):4278–4285, 2022.

R. T. Gandhi, R. J. Landovitz, P. E. Sax, D. M. Smith, S. A. Springer, H. F. Günthard, M. A. Thompson, R. J. Bedimo, C. A. Benson, S. P. Buchbinder, et al. Antiretroviral drugs for treatment and prevention of hiv in adults: 2024 recommendations of the international antiviral society–usa panel. Jama, 333(7):609–628, 2025.

L. Grinsztajn, K. Flöge, O. Key, F. Birkel, P. Jund, B. Roof, B. Jäger, D. Safaric, S. Alessi, A. Hayler, et al. Tabpfn-2.5: Advancing the state of the art in tabular foundation models. arXiv preprint 2511.08667, 2025.

A. Hake and N. Pfeifer. Prediction of hiv-1 sensitivity to broadly neutralizing antibodies shows a trend towards resistance over time. PLoS comp. bio, 13(10):e1005789, 2017.

N. Hollmann, S. Müller, L. Purucker, A. Krishnakumar, M. Körfer, S. B. Hoo, R. T. Schirrmeister, and F. Hutter. Accurate predictions on small data with a tabular foundation model. Nature, 637(8045):319–326, 2025.

A. B. Igiraneza, P. Zacharopoulou, R. Hinch, C. Wymant, L. Abeler-Dörner, J. Frater, and C. Fraser. Learning patterns of hiv-1 resistance to broadly neutralizing antibodies with reduced subtype bias using multi-task learning. PLOS comp. bio, 20(11):e1012618, 2024.

C. Kolberg, J. Kreuer, J. Huurdeman, S. Ouaari, K. Eggensperger, and N. Pfeifer. Tabpfn-wide: Continued pre-training for extreme feature counts. arXiv preprint 2510.06162, 2025.

P. L. Moore. The neutralizing antibody response to the hiv-1 env protein. Current HIV research, 16(1):21–28, 2018.

R. Rawi, R. Mall, C. Shen, S. Farney, A. Shiakolas, J. Zhou, H. Bensmail, T. Chun, N. Doria-Rose, R. Lynch, et al. Accurate prediction for antibody resistance of clinical hiv-1 isolates. sci rep 9: 14696, 2019.

K. S. Shimagaki, G. Kher, R. M. Lynch, and J. P. Barton. Predicting viral sensitivity to antibodies using genetic sequences and antibody similarities. PLOS comp. bio, 22(3): e1014095, 2026.

D. Sinodinos, B. Nikpour, J. Y. Wei, S. Sinha, X. Ma, K. Rehman, S. Yue, and N. Armanfard. Multitask-informed prior for in-context learning on tabular data: Application to steel property prediction. arXiv preprint 2603.22738, 2026.

D. Sok and D. R. Burton. Recent progress in broadly neutralizing antibodies to hiv. Nature immunology, 19(11):1179–1188, 2018.

B. D. Williamson, C. A. Magaret, P. B. Gilbert, S. Nizam, C. Simmons, and D. Benkeser. Super learner prediction of nab panels (slapnap): a containerized tool for predicting combination monoclonal broadly neutralizing antibody sensitivity. Bioinformatics, 37(22):4187–4192, 2021.

World Health Organization. Hiv and aids, 2024. URL https://www.who.int/news-room/fact-sheets/detail/hiv-aids.

H. Yoon, J. Macke, A. P. West Jr, B. Foley, P. J. Bjorkman, B. Korber, and K. Yusim. Catnap: a tool to compile, analyze and tally neutralizing antibody panels. Nucleic acids research, 43(W1):W213–W219, 2015.

