## Supplementary for "Introducing Multi-Task Adaptations for Tabular Foundation Models to Predict HIV Resistance to Broadly Neutralizing Antibodies"

### Predicting Antibody Neutralization of HIV with Multi-Task Tabular Foundation Models

Supplementary Material

#### Supplementary Data

##### Dataset composition and summary statistics

We train and evaluate on the neutralization dataset released by Igiraneza et al., derived from the CATNAP database from 2024. Each bNAb-virus pair is labelled by its $IC_{50}$ with a $50\,\mu g/mL$ cut-off: *resistant* (`phenotype`$= 1$, $IC_{50} \geq 50\,\mu g/mL$) or *sensitive* (`phenotype`$= 0$, $IC_{50} < 50\,\mu g/mL$). Our study uses 370 antibodies - 33 *target* bNAbs, which are the antibodies that are scored, and 337 *accessory* antibodies that enter the training set only - grouped into five epitope-binding classes. In total this comprises 38,830 bNAb-virus pairs over 1,069 distinct Envelope virus sequences, of which 46.4% are resistant (18,008 resistant, 20,822 sensitive). The bNAbs contribute 13,973 pairs (41.2% resistant) and the accessory antibodies 24,857 pairs (49.3% resistant). bNAbs are evaluated with the five-fold cross-validation splits of Igiraneza et al.; accessory antibodies are held entirely in the training folds.

**Table 1** Antibody panel and class balance per epitope-binding class. bNAbs are the evaluated antibodies; accessory antibodies are training-only. %res is the fraction of resistant (`phenotype`$= 1$) pairs.

| | Target bNAbs | | | Accessory antibodies | | |
|---|---|---|---|---|---|---|
| Class | #Ab | Pairs | %res | #Ab | Pairs | %res |
| V1/V2 | 8 | 3,532 | 39.4 | 92 | 5,950 | 69.0 |
| C3/V3 | 9 | 3,771 | 52.8 | 85 | 4,562 | 55.9 |
| CD4bs | 10 | 4,418 | 32.0 | 90 | 8,732 | 37.6 |
| gp120/gp41 | 4 | 935 | 53.0 | 38 | 1,976 | 74.8 |
| MPER | 2 | 1,317 | 35.4 | 32 | 3,637 | 23.0 |
| Total | 33 | 13,973 | 41.2 | 337 | 24,857 | 49.3 |

Per antibody the number of tested viruses varies widely: bNAbs have a median of 370 pairs (min 183, max 868, mean 423), accessory antibodies a median of 44 pairs (min 6, max 503, mean 74). Per-bNAb class balance is likewise uneven (Table 2), ranging from 9% resistant for VRC07 to 80% for 2G12.

**Table 2** Per bNAb sample counts: number of tested viruses (pairs), resistant (`phenotype`$= 1$) and sensitive (`phenotype`$= 0$) counts, and %resistant.

| bNAb | Class | Pairs | Resistant | Sensitive | %res |
|---|---|---|---|---|---|
| PG9 | V1/V2 | 622 | 195 | 427 | 31.4 |
| PG16 | V1/V2 | 462 | 169 | 293 | 36.6 |
| CH01 | V1/V2 | 267 | 156 | 111 | 58.4 |
| PGT145 | V1/V2 | 499 | 189 | 310 | 37.9 |
| VRC26.25 | V1/V2 | 394 | 141 | 253 | 35.8 |
| PGDM1400 | V1/V2 | 687 | 184 | 503 | 26.8 |
| VRC38.01 | V1/V2 | 219 | 167 | 52 | 76.3 |
| VRC26.08 | V1/V2 | 382 | 189 | 193 | 49.5 |
| 2G12 | C3/V3 | 676 | 543 | 133 | 80.3 |
| PGT128 | C3/V3 | 518 | 223 | 295 | 43.1 |
| PGT121 | C3/V3 | 868 | 360 | 508 | 41.5 |
| 10-1074 | C3/V3 | 699 | 286 | 413 | 40.9 |
| PGT135 | C3/V3 | 275 | 169 | 106 | 61.5 |
| DH270.1 | C3/V3 | 184 | 104 | 80 | 56.5 |
| DH270.5 | C3/V3 | 184 | 93 | 91 | 50.5 |
| DH270.6 | C3/V3 | 184 | 81 | 103 | 44.0 |
| VRC29.03 | C3/V3 | 183 | 131 | 52 | 71.6 |
| 3BNC117 | CD4bs | 746 | 114 | 632 | 15.3 |
| b12 | CD4bs | 679 | 503 | 176 | 74.1 |
| VRC01 | CD4bs | 856 | 157 | 699 | 18.3 |
| VRC07 | CD4bs | 370 | 33 | 337 | 8.9 |
| HJ16 | CD4bs | 268 | 190 | 78 | 70.9 |
| NIH45-46 | CD4bs | 245 | 42 | 203 | 17.1 |
| VRC-CH31 | CD4bs | 307 | 60 | 247 | 19.5 |
| VRC-PG04 | CD4bs | 277 | 71 | 206 | 25.6 |
| VRC03 | CD4bs | 298 | 157 | 141 | 52.7 |
| VRC13 | CD4bs | 372 | 86 | 286 | 23.1 |
| 8ANC195 | gp120/gp41 | 240 | 93 | 147 | 38.8 |
| 35O22 | gp120/gp41 | 273 | 196 | 77 | 71.8 |
| PGT151 | gp120/gp41 | 239 | 109 | 130 | 45.6 |
| VRC34.01 | gp120/gp41 | 183 | 98 | 85 | 53.6 |
| 2F5 | MPER | 657 | 384 | 273 | 58.4 |
| 4E10 | MPER | 660 | 82 | 578 | 12.4 |

##### Accessory antibodies by class.

The training-only accessory antibodies, by epitope-binding class, are the following.

**V1/V2 (92):** VRC26.03, VRC26.04, PCT64-35M, PCT64-24F, PCT64-24H, PCT64-35H, PCT64-35G, VRC26.16, VRC38.11, PCT64-24A, VRC26.21, PCT64-35I, VRC26.12, 1393A, 697-D, VRC26.11, VRC26.02, PCT64-18C, PGDM1403, PCT64-35S, PCT64-35N, CH02, PGDM1404, CH03, PCT64-35O, VRC26.01, VRC26.06, VRC38.10, PGDM1402, CH04, QA013.4, PCT64-35C, QA013.32, VRC26.13, VRC26.14, VRC26.28, BG1, VRC26.15, PCT64-18B, QA013.19, VRC26.29, VRC26.09, VRC26.20, VRC26.30, VRC26.32, VRC38.12, PCT64-35D, VRC38.05, PGT143, QA013.3, VRC26.05, VRC26.18, VRC38.07, VRC26.22, PGDM1406, PCT64-18F, PCT64-35E, 1357, 1361, VRC38.13, VRC26.23, PGDM1401, VRC26.24, QA013.53, PGT144, VRC38.03, PGT141, PGT142, VRC26.27, VRC38.09, PCT64-24E, PCT64-35B, VRC26.07, 830A, PCT64-24B, PGDM1405, VRC26.26, VRC26.31, VRC38.08, VRC26.10, VRC38.02, VRC38.06, VRC38.14, VRC26.33, PCT64-35F, PCT64-24G, VRC38.04, PCT64-35K, PCT64-18D, 2158, VRC26.19, VRC26.17

**C3/V3 (85):** PGT130, PGT126, 16G6, PGDM21, 10-1341, 10-1121, BG8, 10-303, PCDN-38B, 4139, 3881, VRC29.01, 5G2, 4487, 4490, 10A3, DH563, PGDM11, 4025, DH270.IA2, CH48, 447-52D, DH270.IA3, F425, DH270.IA1, PCDN-33A, DH270.4, HGN194, 10-847, PGT125, 0.5$\gamma$, 3904, BG18, 3869, 10-1130, 3791, 4508, BF520.1, DH270.2, CH14, 1D9, 4210, VRC29.02, VRC29.04, PGT131, 4022, VRC41.02, 10-1146, 2219, 3906, PGT137, PCDN-38A, 10A37, VRC24, PGT127, AIIMS-P01, VRC21.01, 2557, VRC21.02, DH270.IA4, 10-259, PGT136, PGT122, KD-247, 3074, 1F10, 3694, DH270.3, PGT124, 3019, 10-996, 2558, VRC22.01, 10-410, VRC41.01, PGDM12, 1-79, PGT123, 717G2, 4121, BiIA-DG, 2191, 10-1369, VRC28.01, BiIA-SG

**CD4bs (90):** 8ANC134, N49P11, 1NC9, B21, F105, N60P22, CH105, VRC-CH32, 12A12, VRC02, 12A21, C8, 3BNC62, B9, DRVIA6b, DRVIA1, VRC-CH30, CH104, CH18, 49G2, 179NC75, 561_02_12, DRVIA3, IOMA, CH27, b6, VRC06b, 45-46m28, CH106, 561_01_55, CH235.9, JM4, 3BNC55, 561_01_18, N49P18.1, VRC18, NC37, VRC06, J3, CH13, 45-46m2, JM2, b13, JM4-IgG3, N60P25.1, VRC23b, N49P7.2, Y498, CH17, 3BNC60, DRVIA4, 1F7, N49P19, CH16, VRC16, VRC27,

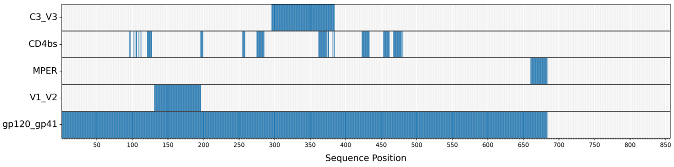


**Figure 1** The Env sequence of the HIV reference genome is shown. For each epitope-binding class the selected amino acid positions when reducing the feature space are marked in blue.

A14, D7, CH98, VRC23, CAP257-RH1, 45-46m25, A16, VRC-PG20, CH103, VRC-CH33, CH45, DRVIA7, VRC-CH34, N6,

#### Supplementary Methods

##### Edge cases of the fold-wise Jaccard similarity

Equation 3 of the main text defines the Jaccard similarity $J(A, B)$ as the ratio of jointly neutralized to either-neutralized viruses on the shared virus panel $V_{AB}$ of two bNAbs $A$ and $B$. Within a cross-validation fold, two situations leave this ratio either undefined (division by zero) or uninformative, which we handle explicitly. In addition to $N_A$ and $N_B$ (the viruses neutralized by $A$ and $B$ on the shared panel $V_{AB}$), let $N_A^{\text{all}}$ and $N_B^{\text{all}}$ denote the viruses neutralized by $A$ and $B$ across the entire training data, not restricted to the shared panel. The full definition is:

$$J(A, B) = \begin{cases} 0 & V_{AB} = \emptyset, \\ 1 & V_{AB} \neq \emptyset,\ |N_A \cup N_B| = 0,\ |N_A^{\text{all}} \cup N_B^{\text{all}}| = 0, \\ 0 & V_{AB} \neq \emptyset,\ |N_A \cup N_B| = 0,\ |N_A^{\text{all}} \cup N_B^{\text{all}}| > 0, \\ \dfrac{|N_A \cap N_B|}{|N_A \cup N_B|} & \text{otherwise.} \end{cases} \tag{1}$$

The four cases, from top to bottom, are:

- **No shared panel** ($V_{AB} = \emptyset$): $A$ and $B$ were never tested against a common virus, so there is no evidence on which to base a similarity, and it is set to 0.
- **Both inactive everywhere** ($|N_A \cup N_B| = 0$ and $|N_A^{\text{all}} \cup N_B^{\text{all}}| = 0$): within the fold neither antibody neutralizes any virus, on the shared panel or elsewhere. Being uniformly non-neutralizing is itself a shared behaviour, so the similarity is set to 1 rather than left as an undefined 0/0.
- **Inactive on the panel but active elsewhere** ($|N_A \cup N_B| = 0$, $|N_A^{\text{all}} \cup N_B^{\text{all}}| > 0$): neither antibody neutralizes any virus on the shared panel, but at least one is active on other viruses, so there is no shared neutralization to measure and the similarity is set to 0.
- **Standard case** (otherwise): the intersection-over-union ratio of Equation 3.

#### Supplementary Results

##### Attention-mass analysis

To verify that the added bias matrices reshape attention as intended, we analyzed attention mass distributions across all 24 attention blocks of the MT-TabPFN model. Two conditions were compared: without a bias, and with the Jaccard bias added. In the first part of the analysis the attention a test sample puts on training samples from the same bNAb is compared to the attention it would put on the samples from the same bNAb by chance. A value of $\rho = 1.0$ indicates that the attention mass a sample puts on samples from the same bNAb is not different from chance. A higher $\rho$ indicates that a sample is paying more attention to samples of the same bNAb than would occur by chance. Figure 2 (top) shows that the mean estimate of $\rho$ over all test samples is substantially higher with the Jaccard bias than without it. Without the bias, $\rho$ remains at the chance level of 1 throughout the early blocks and rises only in the deeper blocks, whereas with the bias $\rho$ is already clearly above chance in the first block and stays above the unbiased condition across all blocks. This shows that the Jaccard bias directs the model's attention toward samples from the same bNAb, which by definition have the highest Jaccard similarity value of 1, and that it does so from the earliest blocks onwards rather than only in the deeper ones. To assess whether the attention bias also shapes the representations of samples from similar bNAbs we computed the cosine-similarity of the internal model's embedding between two samples. We then split the pairs into two groups, one containing the similar pairs ($J \geq 0.5$) and the other the dissimilar pairs ($J < 0.5$). For each block we then compute $R_{\text{sim}}$, the ratio of the mean embedding cosine similarity over similar pairs to the mean over dissimilar pairs,

$$R_{\text{sim}} = \frac{\text{mean}_{J(i,j) \geq 0.5}\ \text{sim}(s_i, s_j)}{\text{mean}_{J(i,j) < 0.5}\ \text{sim}(s_i, s_j)}, \tag{2}$$

where $\text{sim}(s_i, s_j)$ is the cosine similarity between the internal embeddings of samples $s_i$ and $s_j$. $R_{\text{sim}} = 1$ indicates that the embeddings of similar bNAbs are, on average, as similar as those of dissimilar bNAbs, while $R_{\text{sim}} > 1$ indicates that samples from similar bNAbs have more similar embeddings than samples from dissimilar bNAbs. Figure 2 (bottom) shows that $R_{\text{sim}}$ stays close to 1 in both conditions throughout the early blocks, with a small separation in favour of the biased model around blocks 9 to 12. From block 12 onwards, $R_{\text{sim}}$ fluctuates strongly between blocks and exceeds 1 in both conditions, with peaks of comparable or larger height without the bias. The embedding-level separation between similar and dissimilar bNAbs in the deeper blocks is therefore not specific to the Jaccard bias, which instead acts most visibly on the attention mass itself.

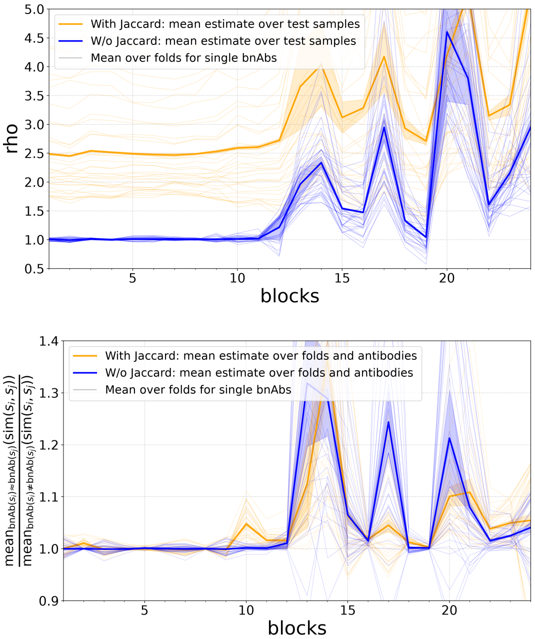


**Figure 2** Internal effect of the Jaccard attention bias across TabPFN blocks, with the bias (yellow) versus without (blue). Faint lines are individual bNAbs; bold lines are the mean estimates. The shaded band around each bold line shows the standard deviation of the mean estimate (over test samples in the top panel, and over folds and antibodies in the bottom panel). **(Top)** Attention-mass enrichment $\rho$ on a sample's own antibody relative to chance ($\rho = 1$ is the chance baseline, $\rho > 1$ indicates preferential self-antibody attention). **(Bottom)** The ratio $R_{\mathrm{sim}}$ of the average target-embedding cosine similarity between samples from Jaccard-similar versus Jaccard-dissimilar antibodies (test→train attention), as defined in Equation (2); $R_{\mathrm{sim}} > 1$ means representations of related bNAbs are pulled closer together.

**Table 3** Model performance per antibody (ROC AUC), reported as mean (std). Best value per row in bold; ties are both marked. ST: single-task. MT-a: multi-task over all antibodies, no accessory antibodies. MT-a$^+$: all antibodies plus all accessory antibodies. MT-c$^+$: epitope-class-restricted with class-specific (split) accessory sets. Subscripts give the task-similarity bias: none, $\mathrm{uni}$ = uniform, $\mathrm{jac}$ = Jaccard. $\mathrm{ep}$ = restricted to epitope positions. All models use a task column. Leading zeros are omitted.

| bNAb | ST | MT-a | MT-a$^+$ | MT-c$^+$ | MT-c$^+_{\mathrm{uni}}$ | MT-c$^+_{\mathrm{jac}}$ | MT-c$^+_{\mathrm{jac,ep}}$ |
| --- | --- | --- | --- | --- | --- | --- | --- |
| **CD4bs** | | | | | | | |
| 3BNC117 | .894 (.026) | .900 (.044) | .867 (.050) | .933 (.034) | .936 (.033) | .936 (.043) | **.948 (.032)** |
| b12 | **.814 (.047)** | .755 (.025) | .670 (.046) | .742 (.060) | .792 (.051) | .803 (.056) | .782 (.057) |
| VRC01 | .866 (.062) | .908 (.021) | .849 (.049) | .900 (.041) | .915 (.036) | **.924 (.033)** | **.924 (.021)** |
| VRC07 | .884 (.074) | .826 (.106) | .701 (.156) | .931 (.054) | .950 (.046) | .950 (.032) | **.958 (.026)** |
| HJ16 | .524 (.033) | .552 (.112) | .550 (.069) | .632 (.045) | .611 (.031) | .640 (.051) | **.669 (.046)** |
| NIH45-46 | .838 (.047) | .800 (.078) | .690 (.150) | .937 (.033) | .944 (.047) | .938 (.017) | **.952 (.028)** |
| VRC-CH31 | .764 (.089) | .858 (.090) | .822 (.123) | .880 (.105) | .884 (.114) | **.901 (.066)** | .888 (.077) |
| VRC-PG04 | .648 (.101) | .872 (.041) | .854 (.073) | .872 (.065) | .882 (.048) | **.890 (.044)** | .862 (.057) |
| VRC03 | .846 (.038) | .862 (.038) | .823 (.016) | .875 (.043) | .905 (.043) | .905 (.031) | **.923 (.037)** |
| VRC13 | .771 (.097) | .679 (.051) | .622 (.030) | .783 (.062) | **.826 (.059)** | .809 (.054) | .800 (.078) |
| **C3/V3** | | | | | | | |
| 2G12 | .894 (.036) | .889 (.030) | .797 (.046) | .862 (.036) | .897 (.033) | **.898 (.027)** | .896 (.036) |
| PGT128 | .866 (.058) | .848 (.053) | .820 (.057) | .913 (.033) | .927 (.030) | .925 (.029) | **.930 (.030)** |
| PGT121 | .934 (.022) | .866 (.017) | .811 (.017) | .927 (.019) | .932 (.019) | .938 (.017) | **.954 (.017)** |
| 10-1074 | .964 (.022) | .901 (.045) | .882 (.046) | .955 (.017) | .955 (.021) | .961 (.026) | **.988 (.009)** |
| PGT135 | .799 (.031) | .749 (.053) | .720 (.056) | .802 (.043) | **.809 (.043)** | .798 (.045) | .807 (.041) |
| DH270.1 | .935 (.055) | .922 (.045) | .844 (.080) | .966 (.019) | .976 (.020) | .971 (.021) | **.980 (.020)** |
| DH270.5 | .938 (.074) | .960 (.035) | .932 (.041) | .973 (.031) | .983 (.022) | .983 (.019) | **.989 (.012)** |
| DH270.6 | .960 (.034) | .955 (.032) | .940 (.020) | .985 (.013) | **.989 (.011)** | .979 (.009) | .986 (.006) |
| VRC29.03 | .813 (.078) | .811 (.047) | .745 (.118) | **.885 (.067)** | .881 (.060) | .872 (.081) | .874 (.084) |
| **MPER** | | | | | | | |
| 2F5 | .939 (.016) | .925 (.013) | .857 (.030) | .949 (.008) | **.952 (.007)** | .951 (.013) | .951 (.019) |
| 4E10 | .697 (.085) | .736 (.075) | .756 (.100) | **.874 (.050)** | .865 (.055) | .858 (.036) | .818 (.034) |
| **V1/V2** | | | | | | | |
| PG9 | .827 (.046) | .895 (.027) | .844 (.040) | .906 (.044) | .919 (.041) | .925 (.025) | **.938 (.013)** |
| PG16 | .822 (.015) | .900 (.018) | .855 (.029) | .925 (.009) | .928 (.008) | .934 (.012) | **.943 (.017)** |
| CH01 | .805 (.077) | .651 (.038) | .677 (.046) | .846 (.033) | .869 (.027) | .891 (.041) | **.896 (.042)** |
| PGT145 | .794 (.033) | .759 (.037) | .711 (.030) | .872 (.026) | .880 (.033) | .885 (.042) | **.893 (.036)** |
| VRC26.25 | .735 (.046) | .853 (.025) | .854 (.042) | .951 (.029) | **.957 (.026)** | .948 (.025) | .953 (.025) |
| PGDM1400 | .885 (.025) | .885 (.031) | .840 (.045) | .952 (.021) | .955 (.021) | .954 (.021) | **.957 (.020)** |
| VRC38.01 | **.803 (.086)** | .618 (.117) | .664 (.098) | .675 (.107) | .707 (.118) | .777 (.104) | .760 (.136) |
| VRC26.08 | .742 (.049) | .867 (.031) | .908 (.005) | .974 (.006) | **.976 (.010)** | .975 (.009) | .974 (.006) |
| **Other** | | | | | | | |
| 8ANC195 | **.873 (.099)** | .687 (.021) | .569 (.068) | .793 (.124) | .800 (.145) | .850 (.087) | .845 (.098) |
| 35O22 | .556 (.061) | .633 (.038) | .635 (.041) | .615 (.063) | .604 (.095) | **.655 (.061)** | .646 (.066) |
| PGT151 | .784 (.066) | .706 (.080) | .606 (.065) | **.879 (.045)** | .869 (.040) | .863 (.042) | .865 (.043) |
| VRC34.01 | .876 (.061) | .661 (.083) | .657 (.091) | **.913 (.059)** | .898 (.068) | .876 (.057) | .879 (.048) |

**Table 4** Model performance per antibody (average precision (AP)), reported as mean (std). Best value per row in bold; ties are both marked. ST: single-task. MT-a: multi-task over all antibodies, no accessory antibodies. MT-a$^+$: all antibodies plus all accessory antibodies. MT-c$^+$: epitope-class-restricted with class-specific (split) accessory sets. Subscripts give the task-similarity bias: none, $\mathrm{uni}$ = uniform, $\mathrm{jac}$ = Jaccard. $\mathrm{ep}$ = restricted to epitope positions. All models use a task column. Leading zeros are omitted.

| bNAb | ST | MT-a | MT-a$^+$ | MT-c$^+$ | MT-c$^+_{\mathrm{uni}}$ | MT-c$^+_{\mathrm{jac}}$ | MT-c$^+_{\mathrm{jac,ep}}$ |
|---|---|---|---|---|---|---|---|
| **CD4bs** | | | | | | | |
| 3BNC117 | .740 (.059) | .742 (.093) | .664 (.077) | .814 (.085) | .831 (.077) | .831 (.094) | **.844 (.085)** |
| b12 | **.916 (.029)** | .890 (.023) | .838 (.029) | .873 (.042) | .906 (.036) | .915 (.032) | .904 (.037) |
| VRC01 | .697 (.107) | .761 (.051) | .676 (.092) | .804 (.072) | .819 (.058) | **.833 (.051)** | .815 (.036) |
| VRC07 | .676 (.172) | .462 (.208) | .351 (.148) | .629 (.175) | .695 (.208) | .639 (.160) | **.707 (.160)** |
| HJ16 | .757 (.052) | .781 (.086) | .773 (.062) | .827 (.054) | .822 (.042) | .831 (.067) | **.845 (.039)** |
| NIH45-46 | .630 (.119) | .524 (.183) | .456 (.221) | .828 (.070) | .848 (.071) | .826 (.061) | **.859 (.064)** |
| VRC-CH31 | .566 (.126) | .700 (.115) | .670 (.127) | .779 (.129) | **.800 (.113)** | .795 (.087) | .789 (.086) |
| VRC-PG04 | .547 (.103) | .781 (.064) | .760 (.134) | .778 (.083) | .801 (.077) | **.807 (.060)** | .786 (.041) |
| VRC03 | .862 (.049) | .887 (.051) | .865 (.021) | .902 (.041) | .922 (.048) | .917 (.025) | **.938 (.028)** |
| VRC13 | .526 (.159) | .434 (.105) | .418 (.073) | .535 (.094) | **.582 (.116)** | .548 (.122) | .549 (.131) |
| **C3/V3** | | | | | | | |
| 2G12 | .961 (.030) | .965 (.013) | .933 (.032) | .957 (.016) | **.967 (.015)** | .965 (.018) | .966 (.018) |
| PGT128 | .848 (.084) | .850 (.059) | .825 (.064) | .905 (.048) | .919 (.040) | .918 (.045) | **.922 (.043)** |
| PGT121 | .922 (.030) | .844 (.035) | .786 (.021) | .898 (.040) | .909 (.033) | .910 (.039) | **.932 (.033)** |
| 10-1074 | .963 (.022) | .902 (.036) | .891 (.036) | .951 (.023) | .950 (.027) | .953 (.037) | **.986 (.009)** |
| PGT135 | .873 (.035) | .843 (.069) | .813 (.060) | .878 (.035) | **.882 (.037)** | .870 (.040) | .878 (.035) |
| DH270.1 | .960 (.030) | .931 (.080) | .871 (.084) | .975 (.017) | .981 (.019) | .980 (.020) | **.984 (.020)** |
| DH270.5 | .950 (.056) | .947 (.061) | .930 (.057) | .974 (.033) | .982 (.024) | .980 (.025) | **.989 (.013)** |
| DH270.6 | .965 (.026) | .920 (.077) | .913 (.045) | .980 (.018) | **.987 (.014)** | .973 (.011) | .983 (.007) |
| VRC29.03 | .912 (.053) | .923 (.028) | .875 (.080) | **.950 (.033)** | .948 (.030) | .946 (.037) | .947 (.036) |
| **MPER** | | | | | | | |
| 2F5 | .956 (.011) | .943 (.005) | .886 (.022) | .957 (.011) | .966 (.005) | .963 (.010) | **.967 (.012)** |
| 4E10 | .469 (.087) | .505 (.136) | .525 (.131) | **.643 (.092)** | .606 (.114) | .589 (.096) | .505 (.086) |
| **V1/V2** | | | | | | | |
| PG9 | .711 (.071) | .795 (.047) | .705 (.075) | .839 (.054) | .854 (.052) | .854 (.052) | **.884 (.034)** |
| PG16 | .763 (.033) | .845 (.029) | .767 (.067) | .900 (.016) | .910 (.011) | .916 (.010) | **.924 (.024)** |
| CH01 | .844 (.062) | .701 (.037) | .755 (.058) | .892 (.026) | .899 (.029) | .929 (.031) | **.931 (.038)** |
| PGT145 | .778 (.031) | .676 (.049) | .641 (.038) | .817 (.044) | .832 (.046) | .839 (.067) | **.852 (.051)** |
| VRC26.25 | .656 (.051) | .773 (.042) | .790 (.055) | .919 (.061) | **.924 (.062)** | .915 (.045) | .912 (.061) |
| PGDM1400 | .806 (.032) | .736 (.054) | .639 (.057) | .903 (.027) | .909 (.026) | **.913 (.027)** | .912 (.043) |
| VRC38.01 | **.929 (.040)** | .829 (.075) | .837 (.086) | .873 (.068) | .882 (.070) | .901 (.074) | .897 (.080) |
| VRC26.08 | .783 (.047) | .886 (.027) | .923 (.013) | .978 (.002) | .980 (.005) | **.982 (.003)** | **.982 (.003)** |
| **Other** | | | | | | | |
| 8ANC195 | .808 (.178) | .662 (.090) | .587 (.124) | .734 (.176) | .771 (.168) | **.819 (.102)** | .816 (.112) |
| 35O22 | .796 (.029) | .826 (.037) | .827 (.041) | .816 (.024) | .813 (.036) | **.833 (.031)** | .832 (.033) |
| PGT151 | .805 (.066) | .738 (.072) | .609 (.059) | **.893 (.046)** | .884 (.043) | .877 (.044) | .882 (.042) |
| VRC34.01 | .873 (.080) | .758 (.068) | .728 (.040) | **.937 (.042)** | .927 (.046) | .903 (.028) | .900 (.024) |
